# Modulation of regional gains reduces sensory attenuation and switches action policy to update an ongoing movement

**DOI:** 10.64898/2026.12.23.776427

**Authors:** Michelangelo Tani, Federica Bencivenga, Krishnendu Vyas, Aishwarya Suresh Dangat, Raffaele Costanzo, Gaspare Galati

**Affiliations:** PhD Program in Behavioral Neuroscience, Department of Psychology, Sapienza University, 00185 Rome, Italy; Department of Psychology, Sapienza University, 00185 Rome, Italy; Neuroimaging Laboratory, LIFE Institute for Research and Health Care Santa Lucia IRCCS, 00179 Rome, Italy; Department of Movement, Human and Health Sciences, Foro Italico University, 00135 Rome, Italy

**Keywords:** reach-to-grasp | online motor control | virtual reality | effective connectivity | fMRI

## Abstract

Our actions take place in a dynamic world, where we often need to adapt to demands that change while we are already moving. The proposed computational mechanisms that support such flexibility, ranging from adjustments in feedback gains to increased prediction error signals, have received little empirical validation. We investigated these mechanisms using dynamic causal modeling (DCM) to estimate effective connectivity in a naturalistic motor task combining virtual reality and real-time motion tracking during functional magnetic resonance imaging (fMRI). Twenty-one human participants followed a cue to grasp the lower or upper part of a virtual object with a power or precision grip. On one-third of trials, the cue unpredictably switched to the other part around movement onset, requiring participants to update their reach and grip mid-flight. DCM revealed that motor update was supported by an increase in regional gain in the dorsal premotor cortex and anterior intraparietal sulcus (aIPS), implementing changes in action policy precision and reducing sensory attenuation through increased sensory gain. Motor updating also increased inhibitory drive from the supplementary motor area (SMA) to the dorsal premotor cortex and from the ventral premotor cortex to aIPS, conveying revised descending predictions about the response set and grip type. Inputs to the primary motor cortex (M1) did not show update-specific modulation despite increased M1 activity, suggesting that this increase reflects stronger indirect input from SMA rather than a change in M1 excitability. These findings provide mechanistic explanations of the regional couplings that support predictive updating of an ongoing movement.

**Significance Statement:** When something changes while we are moving, such as a cup being taken away or an object shifting, we adjust the movement within a second. Using connectivity analysis of neuroimaging data, we show that motor updating relies on reduced sensory attenuation and changes in ongoing action policies through higher gain in premotor and parietal areas, along with revised descending predictions about the response set and hand configuration, rather than changes in motor cortex excitability.

## Introduction

Imagine reaching for a cup when your partner suddenly moves it closer to your hand. Instead of aborting the movement, you can smoothly correct your trajectory and grasp the cup at its new location. Such online adjustments are possible because the brain continuously processes sensory feedback and adapts ongoing movements to changing task demands. Patients with lesions to the posterior parietal cortex (PPC) can show a selective impairment in this ability, known as optic ataxia. When correcting ongoing reaches after a target displacement, these patients tend to complete the movement toward the original location before moving to the new one (1, 2). These seminal observations suggested that the brain can hold the initial and the updated motor plans in parallel. Neurophysiological recordings in macaques support this account (3, 4), which is consistent with the idea that the brain specifies competing potential actions in parallel, as predicted by the affordance competition hypothesis (5). Transcranial magnetic stimulation (TMS) studies pointed to a key role for the left supramarginal gyrus (SMG) and the dorsal premotor cortex (PMd) in reprogramming planned simple movements (6, 7). For more complex movements, such as reaching and grasping, disruption of the anterior intraparietal sulcus (aIPS) and the ventral premotor area (PMv) with TMS impaired grasp adjustments after a visual change in the object (8) and a haptic perturbation of the fingers (9), respectively. Neurophysiological and imaging studies confirmed the role of parietal and frontal regions in reach corrections after target jumps (10, 11) and in reach-to-grasp adjustments after perturbations of hand transport (12). For instance, population activity in macaque PMd signaled the change in motor plan after a target jump earlier than in the primary motor cortex (M1) and PPC (4, 13). However, these studies could not disambiguate the neural mechanisms that implement the updating of an ongoing action.

Two computational accounts suggest candidate mechanisms for motor updating. Optimal feedback control describes movement as the output of a control policy that maps an estimate of the current state of the body onto motor commands through feedback gains (14). The state is estimated by combining predictions with sensory feedback, putatively in PPC (15). Predictive coding (16, 17) and active inference (AIF) (18) describe motor control as a comparison of descending (top-down) predictions with ascending (bottom-up) sensory signals, with the mismatch between them (the prediction error) updating predictions across hierarchical levels. Here, the gain of the populations that encode prediction errors reflects the precision, or expected reliability, of those errors (18). When a movement unfolds unperturbed, sensory (proprioceptive) gains decrease, a phenomenon known as sensory attenuation. Modulation of such sensory gains is therefore a candidate mechanism for motor updating. For instance, when the target of a reach jumps, the feedback gains are first reduced, regardless of the direction of the jump, and then retuned to the new goal within about 100 ms (19). However, these computational accounts allow for the possibility that motor updating also relies on stronger ascending prediction errors or revised descending predictions. In fact, no empirical study has so far adjudicated between these different mechanisms.

Here, we investigated how these mechanisms unfold in the brain by examining connectivity changes during the updating of ongoing naturalistic movements. In a conventional magnetic resonance imaging (MRI) setup, participants may need to tilt their heads forward to see their moving limbs (20) and changes in the environment (e.g., graspable objects) are hard to implement. Instead, we developed a novel system that allowed us to investigate naturalistic actions during functional MRI (Motion Online Tracking Under MRI, MOTUM) (21). This system streams hand, finger, and forearm movements performed in the scanner into an immersive environment in real time, where participants see their movements reproduced by a first-person avatar. We developed a task in which participants reached for and grasped a virtual object. In 33% of trials, a target jump around movement onset forced participants to update both reach direction and hand shape (Fig. 1). We hypothesized that mechanisms of motor updating would be reflected in changes in coupling within the parieto-frontal networks subserving reaching and grasping movements.

**Fig. 1.**
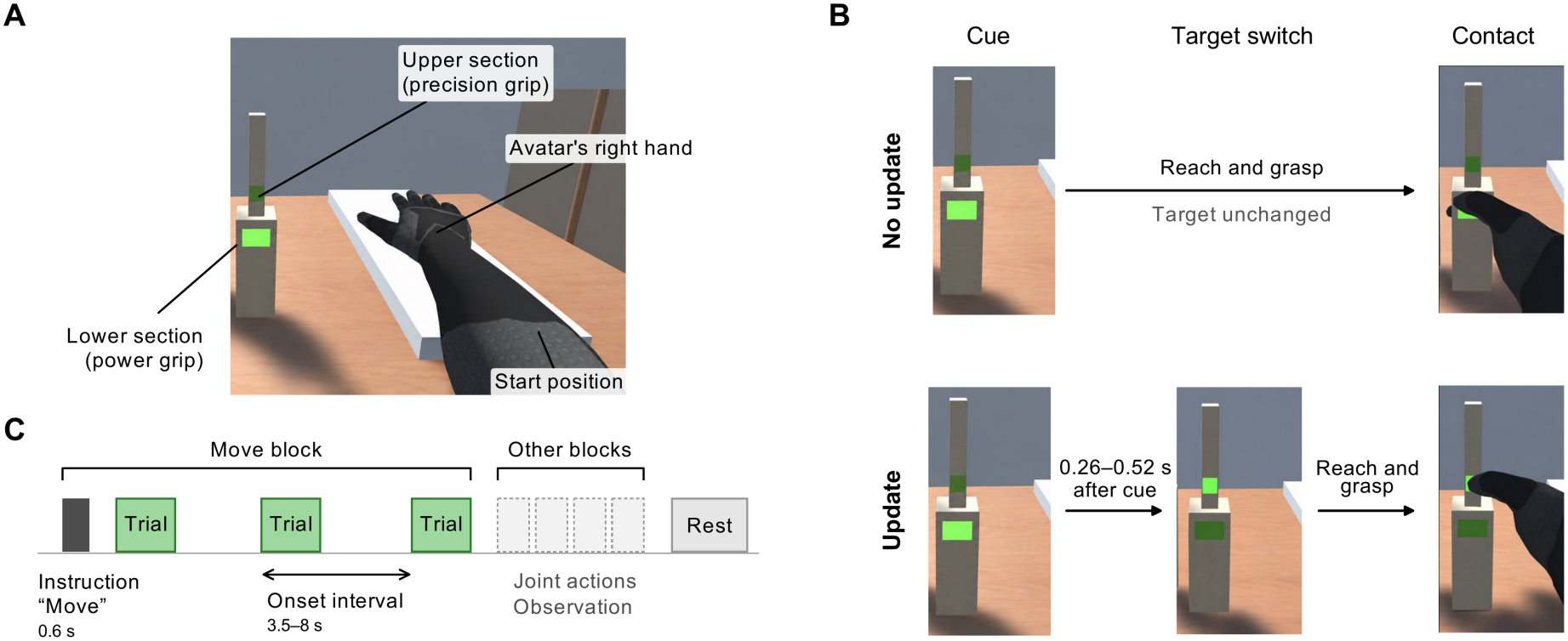
Task and trial structure. (A) The participant’s first-person view of the virtual scene. MOTUM animated the avatar’s right arm, hand, and fingers in real time from the participant’s movements. The target object had a narrow upper section, grasped with a precision grip, and a wide lower section, grasped with a power grip, each carrying a green button that lit up to cue the target. The avatar’s hand started from a white board on the table. (B) No-update and update trials, shown as close-ups of the same view. A button lit up to cue the target (here, the lower section). On no-update trials, the cued section stayed lit until contact. On update trials (one-third of all trials), the lit section switched to the other section 0.26 to 0.52 s after the cue, around movement onset, and participants updated the movement to grasp the new target. Switches in the two directions were equally frequent. (C) Block structure. Each Move block began with an auditory instruction (0.6 s) and contained three trials, with onsets separated by 3.5 to 8 s (exponential distribution, mean 5 s). Rest periods of one block’s duration were interleaved with the blocks, usually one after every five blocks (one Move block and four observation or joint-action blocks).

To test this hypothesis, we estimated the effective connectivity of these networks using dynamic causal modeling (DCM). DCM estimates the strength of forward, feedback, and self-connections and how their strengths differ across conditions. This allowed us to test whether motor updating relies on (i) stronger prediction errors, evident from a stronger modulation of ascending connections from parietal to premotor areas, (ii) revised predictions carried through descending projections from higher-level premotor areas to lower-level premotor areas and parietal areas, (iii) revised precision weighting of prediction errors, evident from a modulation of self-connections (regional gain), and/or (iv) coordination of grasp- and reach-related movement properties achieved through lateral connections within the parietal or the premotor cortex. Our results suggest that several of these mechanisms contribute to motor updating and that changes in policy and sensory attenuation arise through modulation of regional gains, with no detectable change in the ascending connections carrying prediction errors. Furthermore, they suggest that these mechanisms involve coupling among higher-level areas that indirectly increase M1 activity.

## Results

### Updating an ongoing movement increases activity in left motor and premotor areas and the right SMG

We first set out to identify activation patterns during naturalistic reach-to-grasp behavior in trials with and without an online update. Consistent with previous results (20, 22), reach-to-grasp movements, with update and no-update trials pooled, engaged a parieto-frontal and subcortical network: the left (contralateral to the hand) sensorimotor, premotor, and superior parietal cortex contralateral to the moving hand, the occipito-temporal cortex bilaterally, the right parietal and premotor cortex, the cerebellum bilaterally, with peaks in lobules VI, VIII, and IX and in the vermis, and the thalamus, putamen, and pallidum (Fig. 2A and SI Appendix, Table S1).

**Fig. 2.**
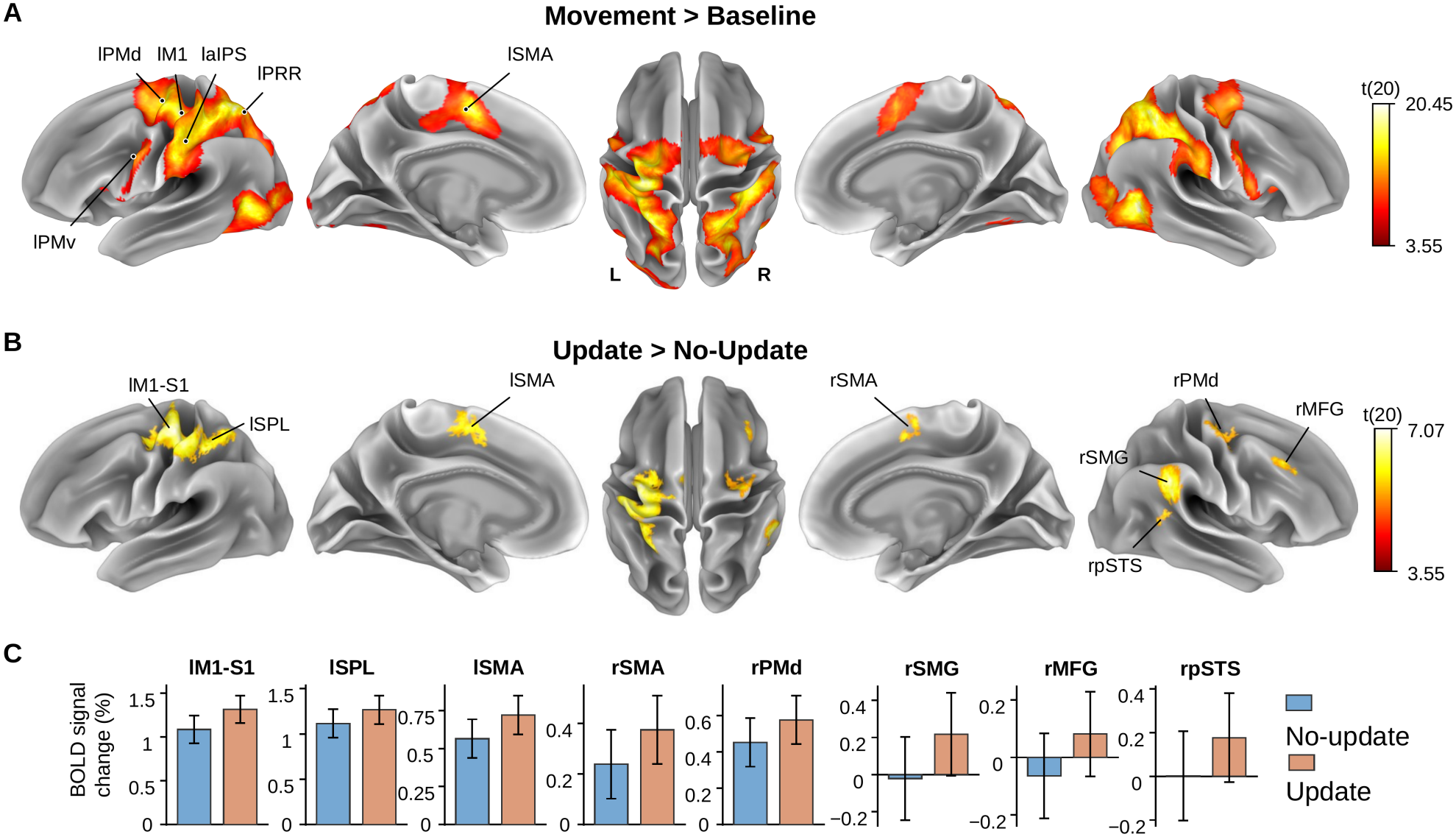
Brain responses during movement and target updating (*N* = 21). (A) Movement > baseline, with update and no-update trials pooled, and (B) update > no-update contrast, on the inflated fsLR surface, shown on lateral and medial views of each hemisphere and on a dorsal view of both hemispheres (center). Clusters were significant at *q* < 0.05 (topological false discovery rate, with an uncorrected cluster-forming threshold *of p* < 0.001). The color scale ranges from *t*(20) = 3.55 to 20.45 in A and from 3.55 to 7.07 in B. In A, dots mark the approximate group-level location of the six left-hemisphere regions included in the dynamic causal model, which were defined in each participant from this contrast (Materials and Methods). In B, labels mark the clusters containing the peaks shown in C (SI Appendix, Table S1). (C) Blood oxygen level-dependent (BOLD) signal change at the peaks on no-update (blue) and update (orange) trials. Bars are group estimates, and error bars are 90% confidence intervals (1.645 SE). At the five peaks on the left, both conditions produced a response. At the three peaks on the right, the response on no-update trials did not differ from baseline. Regions in A: left parietal reach region (lPRR), left anterior intraparietal sulcus (laIPS), left ventral and dorsal premotor cortex (lPMv, lPMd), left supplementary motor area (lSMA), and left primary motor cortex (lM1). Peaks in B and C: left primary sensorimotor cortex (lM1-S1), left postcentral sulcus at the anterior border of the superior parietal lobule (lSPL), left and right supplementary motor area (lSMA, rSMA), right dorsal premotor cortex (rPMd), right supramarginal gyrus (rSMG), right middle frontal gyrus (rMFG), and right posterior superior temporal sulcus (rpSTS). Cerebellar and subcortical clusters are listed in SI Appendix, Table S1.

Update trials elicited stronger responses than no-update trials in two sets of regions (Fig. 2 B and C and SI Appendix, Table S1), exhibiting two distinct profiles (Fig. 2C). In the left sensorimotor cortex at both peaks, in the SMA of both hemispheres, and in the right PMd, both conditions produced a clear positive response, with a stronger response on update trials. This profile fits the known roles of PMd in updating the goal of an action (4, 6, 7, 13) and of SMA in implementing a response switch through dense connections to M1 (23) and to the basal ganglia (24) within a sensorimotor cortico-basal ganglia loop subordinate to a more rostral pre-SMA loop that selects the task set (25). The right SMG, right middle frontal gyrus (MFG), and right posterior superior temporal sulcus (pSTS) responded only on update trials, with responses on no-update trials remaining at baseline. The right SMG, with the right MFG and pSTS, is associated with the ventral attention system, which detects behaviorally relevant changes and reorients to them (26), and the right temporoparietal junction is thought to code mismatches between expected and actual events (27). Because the model included movement duration as a parametric regressor, differences in trial duration alone are unlikely to account for this effect.

### Parieto-frontal couplings during naturalistic movements

Next, we implemented an effective connectivity analysis using DCM. We first defined six left-hemisphere regions in each participant from the effect of movement (Fig. 2A): lPRR and lPMd (reaching circuit), laIPS and lPMv (grasping circuit), and lSMA and lM1, which responded more strongly to update than to no-update trials. Including lM1 allowed us to ask whether its larger response on update trials reflects a change in its gain or in its inputs.

We used DCM to compare the no-update and update conditions to reveal whether and how motor updating changes the parieto-frontal architecture. We estimated a full model, with the modulated connections of our previous studies of pantomimed grasping and pointing (28, 29), and pruned it using Bayesian model reduction (BMR, Materials and Methods). This allowed us to distinguish between precision weighting, assessed through self-connections, and descending predictions and ascending prediction errors, assessed through coupling between higher- and lower-level areas. In this hierarchy, lSMA is above the lateral premotor nodes, which are above the parietal nodes and lM1. Connections from a higher to a lower level are descending (for example, from lSMA to lPMd, lPMv, and lM1, or from lPMd to lPRR and lM1), connections in the opposite direction are ascending (for example, from lPRR to lPMd or from lPMv to lSMA), and connections between lPRR and laIPS or between lPMd and lPMv are lateral.

Values are group posterior means after Bayesian model reduction and averaging (Ep), in hertz for connections and driving inputs. On update and no-update trials, the modulation (B) adds to the baseline coupling (A). Self-connections are log-scaled and remain inhibitory: negative values denote weaker self-inhibition, that is, a higher gain and a stronger response to inputs. Only parameters with a posterior probability above 0.95 are reported. Differences between update and no-update trials are Bayesian contrasts (BC, update minus no-update), considered reliable when the posterior probability of their direction exceeds 0.95 (SI Appendix, Table S2).

At baseline (Fig. 3A), the two parietal nodes were reciprocally excitatory (lPRR to laIPS, Ep = 0.34; laIPS to lPRR, Ep = 0.19), as were lPRR and lPMd (lPRR to lPMd, Ep = 0.36; lPMd to lPRR, Ep = 0.35). lPMd excited the other frontal nodes and lPMv excited lSMA (Ep = 0.13), whereas lSMA inhibited lPRR, lPMd, and lM1, and lM1 inhibited lPMv, lPMd, and lSMA. The two movement conditions drove both parietal nodes similarly (Fig. 3B; Update on lPRR, Ep = 0.79; on laIPS, Ep = 1.03; No-update on lPRR, Ep = 0.96; on laIPS, Ep = 0.90), and the driving inputs did not differ reliably between conditions (SI Appendix, Table S2).

**Fig. 3.**
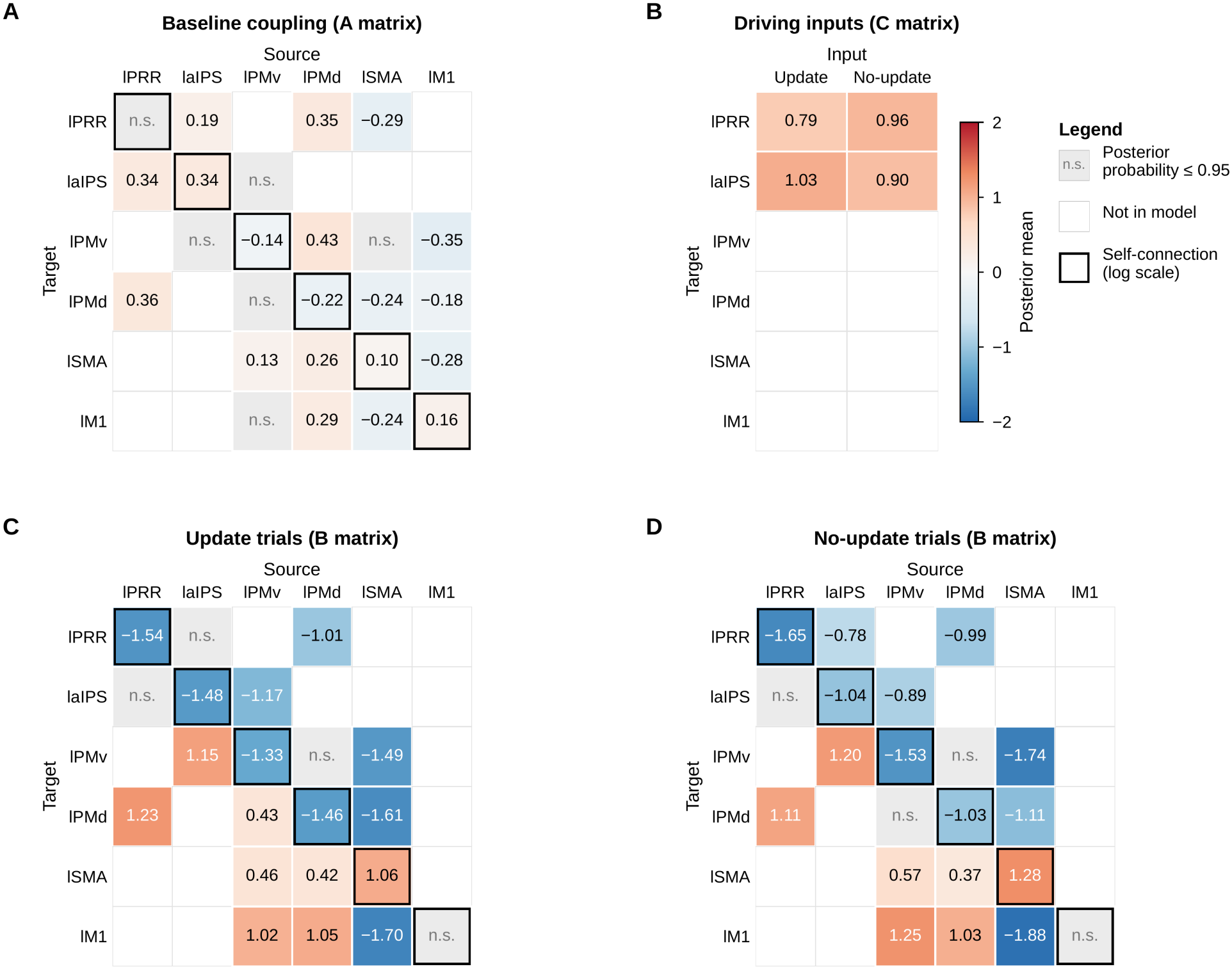
Effective connectivity of the left reach-to-grasp network (*N* = 21). Group posterior means after Bayesian model reduction and averaging. (A) Baseline coupling (A matrix). (B) Driving inputs of update and no-update trials (C matrix). (C and D) Modulation of coupling on update (C) and no-update (D) trials (B matrix). Columns are source regions (inputs in B) and rows are target regions. Values are shown for parameters with a posterior probability above 0.95. n.s., parameter in the model with a posterior probability of 0.95 or less. Empty cells indicate parameters omitted from that matrix. Between-region values and inputs are in hertz. Outlined diagonal cells are self-connections, which are log-scaled. In the A matrix, values are relative to the prior self-inhibition of −0.5 Hz, and in the B matrix they are changes in self-inhibition: positive values denote stronger and negative values weaker self-inhibition (disinhibition), and self-connections remain inhibitory. Differences between update and no-update trials were tested with contrasts on the parametric empirical Bayes (PEB) posterior (SI Appendix, Table S2). Regions: left parietal reach region (lPRR), left anterior intraparietal sulcus (laIPS), left ventral and dorsal premotor cortex (lPMv, lPMd), left supplementary motor area (lSMA), and left primary motor cortex (lM1).

#### Inhibitory-excitatory parieto-frontal loops during naturalistic movements

Movement on both update and no-update trials reshaped this baseline architecture (Figs. 3 C and D and 4). Previous studies using DCM for visual perception (30, 31) and action execution (22, 28, 29, 32) have found a consistent organizational pattern linking higher- and lower-level areas, with inhibitory descending projections and excitatory ascending projections. Here, we found a similar pattern in both the reaching (lPRR-PMd) and grasping (aIPS-PMv) parieto-frontal circuits. DCM results showed that across movement conditions, these circuits were linked through excitatory-inhibitory loops: lPRR and laIPS exerted a positive influence on lPMd and lPMv, respectively (lPRR to lPMd: No-update, Ep = 1.11, Update, Ep = 1.23; laIPS to lPMv: No-update, Ep = 1.20, Update, Ep = 1.15), and received an inhibitory influence, which was excitatory (lPMd to lPRR) or absent (lPMv to laIPS) at baseline (lPMd to lPRR: No-update, Ep = -0.99, Update, Ep = -1.01; lPMv to laIPS: No-update, Ep = -0.89, Update, Ep = -1.17). We found this pattern also between the premotor nodes and lSMA, with excitatory input from lPMv and lPMd to lSMA (lPMv: No-update, Ep = 0.57, Update, Ep = 0.46; lPMd: No-update, Ep = 0.37, Update, Ep = 0.42), and both premotor nodes also excited lM1 (lPMv: No-update, Ep = 1.25, Update, Ep = 1.02; lPMd: No-update, Ep = 1.03, Update, Ep = 1.05). Compared to baseline, lSMA strengthened its inhibitory influence on lPMd and lM1 and inhibited lPMv (to lPMv: No-update, Ep = -1.74, Update, Ep = -1.49; to lPMd: No-update, Ep = -1.11, Update, Ep = -1.61; to lM1: No-update, Ep = -1.88, Update, Ep = -1.70). This inhibition may serve inhibitory control during the ongoing movement and was not found in previous DCM studies of simpler movements such as pantomimed grasping (28).

Movement increased the regional gain, and therefore the responsiveness to inputs, in parietal and frontal areas with the exception of lSMA, where the gain decreased, and lM1, whose gain was not modulated in either condition. In DCM models, this is signaled by a modulation of the self-connections, where negative values represent a decrease in self-inhibition (lPRR: No-update, Ep = -1.65, Update, Ep = -1.54; laIPS: No-update, Ep = -1.04, Update, Ep = -1.48; lPMv: No-update, Ep = -1.53, Update, Ep = -1.33; lPMd: No-update, Ep = -1.03, Update, Ep = -1.46; lSMA: No-update, Ep = 1.28, Update, Ep = 1.06).

#### Motor updating increases regional gains and modulates descending and lateral projections in the parieto-frontal circuits

By estimating the modulatory effects for each (i) ascending, (ii) descending, (iii) self-, and (iv) lateral connections, the DCM adjudicated between the hypotheses that motor update relies on updated (i) prediction error signals, (ii) predictions, (iii) precision weighting, and/or (iv) competitive representations of grasp- and reach-related movement properties. First, we found that (i) no ascending connection from parietal to premotor areas, conveying stronger prediction errors, was differently modulated across conditions. We also observed that (ii) motor updating elicits a revision in predictions that flow through descending projections from lSMA to premotor areas and from premotor to parietal areas. The inhibitory drives from lSMA to lPMd and to lPMv were respectively stronger and weaker on update than on no-update trials (BC = -0.48 and 0.23). Furthermore, the inhibitory drive from lPMv to laIPS was stronger on update than on no-update trials (BC = -0.29). Next, we found that (iii) motor updating relies on revised precision weighting of prediction errors. In DCM models, precision weighting mechanisms are signaled by the modulation of regional gains as assessed by self-connections. Our results revealed that motor updating increased regional gains in lPMd and laIPS, as indicated by a further decrease in their self-inhibition compared to the no-update condition (BC = -0.44 and -0.42, respectively). Finally, we found that (iv) motor updating modulates lateral connections within parietal and frontal areas. In predictive coding accounts, lateral interactions among error units within the same hierarchical level decorrelate prediction errors and parameterize their covariance structure (33). When two prediction errors covary, lateral connections can whiten the signals by reducing their correlation so that they carry less redundant information. In the update condition, the target changed early in the reach, requiring a rapid change in the reach direction while the hand configuration could be gradually adjusted as the fingers approached the object. Reach and grasp corrections therefore unfold on different timescales that fMRI cannot distinguish because the signal integrates activity over seconds. The DCM instead revealed how the resolution of competitive representations of grasp- and reach-related movement properties is implemented through lateral interactions. We observed that only in the update condition lPMv exerted an excitatory drive on lPMd (Ep = 0.43), although the difference between conditions was not reliable (BC = 0.17). Furthermore, while in the no-update condition the positive baseline influence from laIPS to lPRR turned negative during movement (Ep = - 0.78), this connection was not modulated on update trials, so it was more positive than on no-update trials (BC = 0.58) (Fig. 4 and SI Appendix, Table S2).

**Fig. 4.**
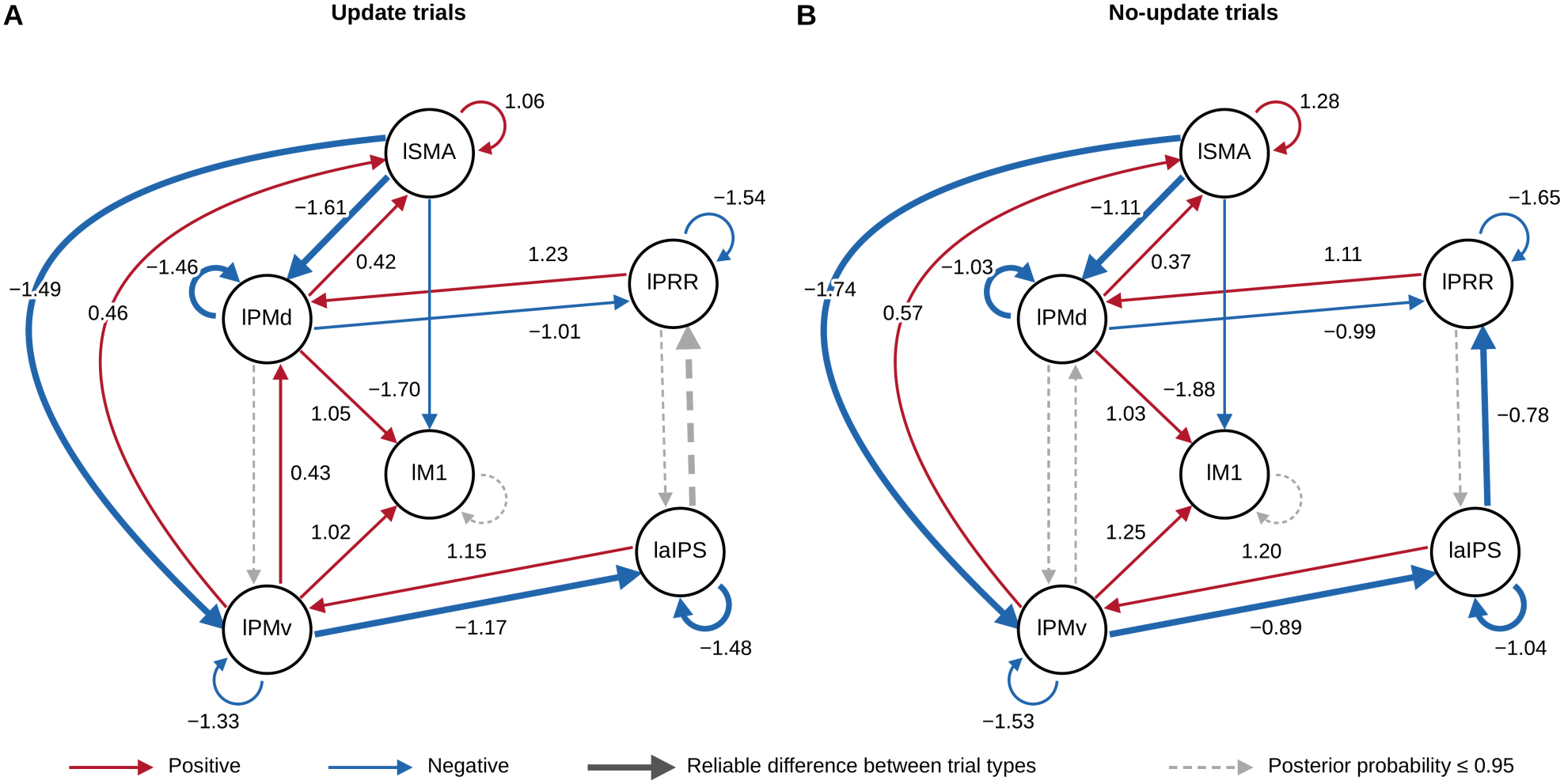
Modulation of effective connectivity during movement (*N* = 21). Model of the left reach-to-grasp network on update (A) and no-update (B) trials, showing movement-related modulation of the connections included in the B matrix (group posterior means after Bayesian model reduction and averaging). Solid arrows show modulations with a posterior probability above 0.95, red for positive and blue for negative values, in hertz. Dashed gray arrows are modulations included in the model with a posterior probability of 0.95 or less. Loops are self-connections, which are log-scaled: positive values denote an increase and negative values a decrease in self-inhibition (disinhibition), and self-connections remain inhibitory. Thick arrows mark the six connections whose modulation differed between update and no-update trials: from lSMA to lPMd and lPMv, from lPMv to laIPS, from laIPS to lPRR, and the gains of lPMd and laIPS (Bayesian contrasts, posterior probability of the direction of the difference above 0.95, SI Appendix, Table S2, Materials and Methods). The values are those of Fig. 3 C and D, and Fig. 3 A and B show baseline coupling and driving inputs. Regions: left parietal reach region (lPRR), left anterior intraparietal sulcus (laIPS), left ventral and dorsal premotor cortex (lPMv, lPMd), left supplementary motor area (lSMA), and left primary motor cortex (lM1).

Overall, updating an ongoing movement relied on an update of descending predictions (modulation of inputs from lSMA to lPMv and lPMd, and from lPMv to laIPS), precision weighting (in lPMd and laIPS), and competitive representation across grasp and reach (modulation of inputs from laIPS to lPRR). These mechanisms support the switch to a novel response set driven by the change in the target (descending predictions from lSMA), a change in action policies (regional gain in lPMd), the suspension of sensory attenuation to allow sensory feedback to inform the updated movement (regional gain in laIPS and descending projection from lPMv to laIPS), and the coordination of grasp and reach (lateral connection from laIPS to lPRR). Importantly, neither the regional gain of lM1 nor its inputs were modulated differently across conditions, suggesting that updating is resolved at higher levels of the motor hierarchy.

## Discussion

The mechanisms through which the brain updates an ongoing movement have been formalized in theory, but received little empirical validation in realistic settings. Here, we used real-time hand tracking and virtual reality to create a naturalistic task in which human participants had to revise their motor plan after the target changed. We used Dynamic Causal Modeling (DCM) to distinguish among predictive mechanisms supporting the update of an ongoing action. Our results suggest that this requires a change in policy, a dampening of sensory attenuation to increase the weight assigned to ascending prediction errors, and an increase in coordination between reach- and grasp-related movement properties. Importantly, activity in M1 increases during motor updating as a consequence of these higher-level mechanisms.

### Attentional and motor drives for updating the behavioral goal

A target jump requires attentional modulation and motor reprogramming. Our univariate analyses revealed two different patterns of brain activity that correspond to these processes. A set of right-lateralized regions, with the strongest effect in the right SMG, was activated only when motor updating was required. The right SMG is part of the ventral attention system, which detects behaviorally relevant changes and reorients attention to them (26), with the right temporoparietal junction, where this cluster lies, encoding mismatches between expected and actual sensory, motor, or cognitive events (27). The left M1-S1, the bilateral SMA and PMd responded to both no-update and update trials, with a stronger response on update trials. Their activity supports the change of goal of an action (PMd) and the implementation of a response switch (SMA). As part of a posterior sensorimotor cortico-basal ganglia (BG) circuit, SMA neurons implement a motor response switch and control motor output through their dense connections to M1 (23) and the BG (24). Importantly, mass-univariate analyses assume independence across voxels in the brain. We therefore used DCM to estimate effective connectivity and model how neural populations influence each other, characterizing the underlying computational mechanisms.

#### Brain connectivity during restrained and naturalistic movements: which differences?

As for visual perception (30, 31) and action execution (22, 28, 29, 32), our DCM results reveal a precise organizational pattern linking higher- and lower-level areas, with inhibitory descending projections and excitatory ascending projections. Compared to less naturalistic movements (28, 29), coordinating reach- and grasp-related movement properties during naturalistic movements also required an increase in inhibitory control over the ongoing action through stronger inhibition from lSMA to the premotor cortex and lM1, along with an excitatory input from lPMd to lM1. This supports the idea that a careful progression toward more naturalistic tasks can help determine whether evidence from restrained, stereotyped tasks can explain the complexity of natural behavior.

#### Predictive mechanisms during motor update

The results of the univariate analysis revealed that in the left hemisphere, motor updating increased activity in lM1, lSMA, and lPMd (the latter only in the ROI-based analysis). The DCM provides a mechanistic explanation for these results. Neither the inputs to lM1 nor its regional gain were modulated differently between conditions. However, updating modulated the projections from lSMA to the premotor cortex and the regional gain of lPMd and laIPS, as well as the descending projection from lPMv to laIPS and the lateral interactions. Therefore, the effect of updating appears to arise in high-level areas and then propagate down the motor hierarchy to lM1, as predicted by the hierarchical active inference framework.

#### Motor updating switches response set and reshapes the hand configuration through descending predictions

We found that during update trials, descending projections from lSMA to the premotor cortex convey revised predictions about the response set. This prompts a revision of the action goal (through stronger inhibitory control over lPMd) and of predictions about the hand configuration (through weaker inhibitory control over lPMv). Motor updating also increased the inhibitory drive from lPMv to laIPS in the grasping circuit, likely carrying updated predictions about grip type. We previously showed that the inhibitory drive from lPMv to laIPS was released when participants imagined grasping without moving (28). Updating lies at the opposite end of the motor-imagery spectrum because it requires a rapid adjustment of the motor program and continuous, precise estimation of how the desired hand position and configuration should be revised given their current state.

#### Motor updating resets policy selection, suspends sensory attenuation, and requires coordinated reach and grasp representations

During motor updating, regional gain increased in lPMd. This can reflect greater precision assigned either to high-level (goal-related) prediction errors or to beliefs about available policies for achieving the goal, that is, the confidence in the optimality of the selected action (34). In the first account, the change of target makes the current action goal no longer appropriate, raising the precision assigned to the high-level prediction errors. In the second account, increased policy precision supports selection of a new action policy to achieve the updated goal. In a hAIF model of reaching to one of several potential targets, reducing policy-selection precision produced near-akinetic behavior, with the simulated arm remaining between targets as the model failed to select one confidently (34, 35). The policy-selection account is consistent with recordings in monkeys showing that a change in target location alters the motor plan earlier in PMd than in primary motor or posterior parietal cortex (4), given the role of PMd in goal selection (36–38). This also suggests that disrupting PMd with TMS impairs rapid reprogramming (6, 7) by interfering with the change in policy.

We also found increased regional gain in laIPS during motor updating. This may reflect an increase in low-level precision weighting assigned to sensory evidence about hand configuration. In AIF accounts of motor control, sensory attenuation is necessary to reduce the precision of proprioceptive signals during movement, allowing descending predictions to guide motor output (18, 34). Our task forced participants to interrupt a planned movement and therefore to suspend sensory attenuation by giving greater weight to sensory evidence relative to prior beliefs as the movement unfolded. The DCM results suggest that this is achieved through increased laIPS gain. This suggests that disrupting aIPS with TMS impairs online grasp adjustments (8) by interfering with the reduction of sensory attenuation.

The DCM results presented so far show that most update-related modulations involve grasp-related areas; however, examining lateral interactions can help explain how the grasping and reaching circuits coordinate to correct both movement components. In our DCM results, the lateral connection from laIPS to lPRR was more positive on update than on no-update trials, and lPMv excited lPMd only on update trials, although this difference was not reliable. This could contribute to coordinating information about the hand vector (lPRR-lPMd) and hand configuration (laIPS-lPMv).

#### The primary motor cortex: which role?

We can now return to the question raised in the Results: is M1 more active on update trials because its excitability increased or because it received greater input? Our results point towards the second explanation. The regional gain of lM1 was not modulated in either condition, making a change in M1 excitability unlikely. We also found no condition-dependent modulation of the inputs to M1 from SMA or the premotor areas. This suggests that updating is resolved at higher levels of the motor hierarchy and that M1 relays revised descending predictions to the spinal cord, where they are fulfilled through spinal reflex arcs (18). A possible alternative is that areas included in our model influence M1 through connections that were not modeled, such as direct projections from PRR or aIPS. We consider this less likely because tract-tracing studies in monkeys indicate that these parietal areas project extensively to the premotor cortex, with more limited projections to M1 (39, 40). However, we cannot exclude that loops involving the basal ganglia or cerebellum, not included in our model, could also contribute to the M1 effect. Notably, updated predictions could also reach the spinal cord through direct descending projections (41) from premotor (42, 43) and parietal areas (44, 45).

#### Optimal feedback control and affordance competition perspectives

Recent extensions of optimal feedback control predict that in dynamic conditions, such as a target jump, parameters such as movement costs or expected perturbations will gradually change during the movement (46). In monkeys, transient deactivation of parietal area 5 or PMd during motor corrections produced deficits similar to those of a feedback control model in which the gain of the state estimator (Kalman gain) or of the control policy (feedback gain) was reduced, respectively (47). In this account, the increased gain of lPMd we observed could reflect the retuning of the control policy for the reach, consistent with the earlier change of the motor plan in PMd than in primary motor and posterior parietal cortex (4). The increased gain of laIPS when the grip has to change during the reach could reflect a larger Kalman gain, that is, a larger weight of sensory feedback relative to prior beliefs in the estimate of the hand configuration (15). This is the same reweighting described above in terms of sensory attenuation within the AIF framework. The descending projections from premotor to parietal nodes would then convey the predictions that the state estimator compares with sensory feedback.

The affordance competition hypothesis assumes that potential actions are specified in parallel in parieto-frontal circuits and compete for selection (5, 37, 48, 49), with the available actions changing throughout the movement as the brain generates predictions about future or alternative opportunities. Competition occurs in parallel at different levels of the hierarchy, which influence one another through top-down and bottom-up signals. When the action needs to be updated online based on external inputs, as in our task, higher levels encode competition between goals, as suggested by the modulation of regional gain in PMd, an area involved in switching motor plans (38), and propagate reference signals to lower levels, as suggested by the modulation of the descending connection from PMv to aIPS. Yet, higher levels do not prescribe how the lower level should operate to reach the goal. Competition thus continues at lower levels among alternative ways to achieve the higher-level goal, such as different movement vectors or hand configurations. The gain change in aIPS and the modulation of lateral interactions may reflect this competition.

Both accounts thus converge on the same reading of our results: updating retunes the gains of lPMd and laIPS and the descending predictions, without stronger ascending signals within the hemisphere contralateral to the effector.

## Limitations and future directions

In the update condition, target location and grip changed together, so we could not assess the relative contributions of the reach and grip corrections. Furthermore, no haptic feedback was delivered at object contact. Future studies can implement different tasks and integrate them with haptic devices to extend our investigations to even more naturalistic scenarios. Our DCM was limited to the hemisphere contralateral to the moving hand, so it did not include the right supramarginal gyrus, which showed the strongest effect of motor updating. An interhemispheric model could show how putative attentional mechanisms arising from the right hemisphere contribute to the motor correction. Finally, in DCMs the sign of a single parameter does not map one-to-one onto its effect on regional activity; for instance, an inhibitory influence on a region that itself exerts inhibition can have a net excitatory effect. In silico simulations that vary individual parameters of the fitted model and examine the predicted regional responses would help to interpret these effects.

## Conclusion

By applying DCM to a reach-to-grasp task performed in virtual reality during fMRI, we found that updating an ongoing movement relied on higher-order mechanisms: a switch of the response set conveyed by descending projections from lSMA, and a change of action policy and a suspension of sensory attenuation through higher gain in lPMd and laIPS. These mechanisms drive activity in the primary motor cortex only indirectly, and they operate within the same excitatory-inhibitory parieto-frontal loops described in less naturalistic tasks. Their dysregulation could contribute to deficits in movement initiation and slowness of movement, as in Parkinson’s disease (50). Together, our results reveal the mechanisms through which flexible motor behavior is implemented.

## Materials and Methods

### Participants

Twenty-one right-handed volunteers (15 females, aged 20 to 30 years, mean ± SD 25.3 ± 2.4 years) with normal or corrected-to-normal vision and no history of neurological or psychiatric conditions gave written informed consent. Handedness was assessed with the Edinburgh Handedness Inventory (51). Three additional participants were tested but excluded from all analyses because their scores on this inventory classified them as ambidextrous. The study was approved by the regional research ethics committee (Prot. CE/PROG.932) and conducted in accordance with the Declaration of Helsinki.

### Apparatus and procedure

Data were acquired on a 3 T Siemens Prisma scanner at the IRCCS Santa Lucia Foundation in Rome. MOTUM tracked infrared markers on the right arm with three MR-compatible motion-capture cameras and finger flexion with a 14-sensor MR-compatible glove, and Unity merged the two streams in real time to animate a humanoid avatar, seen from a first-person viewpoint through MR-compatible binocular goggles. Each session began with calibration of the cameras and glove and adjustment of the virtual scene to the participant’s arm length and range of motion. Before scanning, participants practiced until they reported a stable sense of ownership of, and agency over, the virtual arm. The system and procedure are described in full in Bencivenga et al. (21) and in SI Appendix.

### Stimuli and task

A virtual table held a bottle-shaped object made of two superimposed square cuboids: a narrow upper section for a precision grip between the thumb and index finger and a wider lower section for a whole-hand power grip. A green button on each section could light up to cue the target section, which participants reached for and grasped. The right hand started beside the hip on the scanner bed and was shown resting on the virtual table. On one-third of the trials (Update condition), randomly interleaved within the run, the lit section switched to the other section at one of ten preset delays between 258 and 521 ms after the cue (measured mean 436 ms), that is, around movement onset. Switches in the two directions were equally frequent. On two-thirds of the trials, no switch occurred, and the movement proceeded without interruption (No-update condition). The “Move” blocks began with an auditory instruction (0.6 s), contained three trials with exponentially jittered onsets (mean 5 s, range 3.5–8 s), and were interleaved with rest periods of one block’s duration, usually one after every five blocks. Each participant performed 60 trials (20 update and 40 no-update) across five runs in Move blocks. These blocks were part of a broader design in which participants could act solo (“Move” blocks, described above), only observe the light switch without moving (“Observation” blocks), or act jointly with a virtual partner (“Joint-action” blocks). The observation and joint-action blocks were treated as conditions of no interest in this study. Trial lists, counterbalancing, and auditory stimuli are described in depth in SI Appendix.

### Image acquisition

T1- and T2-weighted structural volumes (1 mm isotropic) were acquired with prospective motion correction. Functional images were acquired using a T2*-weighted gradient-echo echo-planar imaging sequence with a multiband factor of 6 and 2.4 mm isotropic voxels (repetition time 800 ms, echo time 30 ms, flip angle 52°, 60 slices), and two spin-echo volumes with opposite phase encoding were acquired for field mapping. Participants completed five task runs (569.5 ± 19.5 volumes, mean ± SD) and one resting-state run, not analyzed here (full parameters in SI Appendix).

### Image preprocessing

MRI data were preprocessed with fMRIPrep 24.0.1 (RRID:SCR_016216) (52, 53). Cortical surfaces were reconstructed with FreeSurfer 7.3.2. Functional runs were motion-corrected, corrected for susceptibility distortion with the spin-echo field maps, coregistered to the anatomical reference with boundary-based registration, and resampled to the 91k-grayordinate space of the Human Connectome Project (54), which combines fsLR 32k cortical surfaces with 2 mm subcortical voxels. The fMRIPrep boilerplate is in SI Appendix.

### Image analysis

Functional data were analyzed with a general linear model (GLM) in SPM12, after smoothing with a 6 mm FWHM kernel applied geodesically on the cortical surface and separately within each subcortical structure. Each trial was modeled as a 3 s boxcar time-locked to trial onset (the cue followed after 0.35 s on average) and convolved with the canonical hemodynamic response function, with a 128 s high-pass filter and an AR(1) model of serial correlations. We fitted two GLMs. Both modeled update and no-update trials with separate regressors within each block type. A separate regressor modeled error trials. In one GLM, used to generate whole-brain activation maps, a trial-wise modulator of movement duration, mean-centered within condition, was used to capture differences in duration across trials. A second GLM was used specifically to extract the regional time series for the DCM analysis. In this second GLM, movement duration was not included as a parametric modulator, and all joint-action and observation trials were pooled into separate regressors by block type and treated as effects of no interest. Nuisance regressors were framewise displacement, five anatomical CompCor components, and a constant. We entered the contrast images from the 21 participants into one-sample t tests for movement (update and no-update trials pooled versus baseline) and for the update > no-update contrast. Clusters were considered significant at a topological false discovery rate of *q* < 0.05 (55), with a cluster-forming threshold of *p* < 0.001 uncorrected.

### Behavioral analysis

Contact with the object was identified offline from the recorded trajectories of the thumb and index finger. Trials that ended on the uncued section of the object were scored as errors and excluded. Movement duration was computed as the interval from trial onset to contact. Per-participant mean durations and error percentages were compared between update and no-update trials with paired *t* tests, with Cohen’s *d_z_* as the effect size. Participants performed the task accurately in virtual reality. Errors were rare across participants, occurring on 18 of 420 update trials and 16 of 840 no-update trials. Error rates did not differ significantly between conditions (within-participant percentages, mean ± SD, 4.29 ± 8.56% versus 1.90 ± 3.05%, t(20) = 1.24, p = 0.229, dz = 0.27). On update trials, participants took an average of 123 ms longer to complete the reach-to-grasp movement (mean ± SD, 1.669 ± 0.225 s versus 1.546 ± 0.226 s, 95% CI of the difference [79, 167] ms, t(20) = 5.79, p = 1.16 × 10⁻⁵, dz = 1.26), based on the 1,202 correct trials for which movement duration could be recovered.

### Dynamic causal modeling

#### Region definition and time-series extraction

Six left-hemisphere regions were modeled: the parietal reach region (lPRR), the anterior intraparietal sulcus (laIPS), the ventral and dorsal premotor cortex (lPMv and lPMd), the supplementary motor area (lSMA), and the primary motor cortex (lM1). Regions were defined in each participant from the effect of movement (Fig. 2A) rather than from the update contrast, so that their selection was independent of the effect of updating and every region was engaged in both trial types. Regions were delineated with watershed segmentation of the individual surface map around single activation peaks (maximum 300 nodes) (56), guided by established anatomical landmarks, such as the hand knob for M1 (SI Appendix). Each region’s time series was summarized as the first eigenvariate of the data from the DCM-specific GLM, adjusted for effects of no interest. To compare the responses of these regions between conditions, we fitted the GLM used for the activation maps to the first eigenvariate of each region in each participant and compared the parameter estimates for update and no-update trials with paired t tests, with Holm correction for the six regions (see Supplementary Information for the results).

#### Model specification

Dynamic causal modeling (57) represents neural dynamics as a function of intrinsic coupling (A), its modulation by experimental conditions (B), and direct driving inputs (C), linked to the blood oxygen level-dependent (BOLD) signal by a hemodynamic model (58, 59). Effective coupling during a condition is the sum of the A and B matrices. Self-connections are inhibitory and log-scaled relative to a prior self-inhibition of −0.5 Hz (60). A value of zero corresponds to the prior. Positive values denote stronger self-inhibition and lower sensitivity to inputs (a decrease in gain), and negative values denote weaker self-inhibition, or disinhibition (an increase in gain). Self-connections remain inhibitory whatever the sign of the parameter. For between-region connections, positive values indicate excitatory influences, and negative values indicate inhibitory influences. The A matrix included reciprocal connections between the two parietal nodes, between each parietal node and its premotor target, and among the two lateral premotor nodes, lSMA, and lM1, plus a projection from lSMA to lPRR. The parieto-premotor connections follow the anatomical pathways described by tract-tracing studies in monkeys (40, 61). The two inputs (update and no-update Move trials) drove both parietal regions and were allowed to modulate the same subset of connections (SI Appendix), selected from our previous connectivity work on grasping and visuomotor tasks (28, 29).

#### Estimation and group-level analysis

We inverted the models for each participant using variational Laplace (62). The models explained a median of 24.4% of the BOLD variance (range 10.0% to 35.5%) across the full time series, which included the observation and joint-action trials that the DCM did not model (Stimuli and task). Group inference used parametric empirical Bayes (PEB) models (63, 64) with a design matrix of ones, estimated separately for the A, B, and C matrices (65) to avoid dilution of evidence. Bayesian model reduction pruned weakly supported parameters, and Bayesian model averaging combined the retained models (64, 66). We deliberately did not compare families of reduced models in which the modulation of whole classes of connections (ascending, descending, lateral, or intrinsic) was switched off (67). The full model reflected our prior beliefs because we selected its modulatory connections based on previous studies (28, 29). We aimed to characterize all modulatory effects supported by the data. Parameters with a posterior probability above 0.95 were considered reliable. We modeled update and no-update trials as two conditions of the same DCM and compared them using Bayesian contrasts (28, 65) on the PEB posterior before reduction. We compared the two driving inputs and the modulation of connections that showed evidence of modulation in at least one condition. We considered a difference reliable when its posterior probability in the observed direction exceeded 0.95.

## Use of AI Tools

The authors used Claude (Anthropic) for grammar and syntax checking. The authors reviewed and revised all the suggested changes from Claude and take full responsibility for the content of the article.

## Data, Materials, and Software Availability

Anonymized MRI data in Brain Imaging Data Structure (BIDS) format and analysis code will be available from the corresponding author upon request, subject to a formal data-sharing agreement and approval by the requesting researcher’s local ethics committee.

## Acknowledgments

The authors thank Peter Zeidman and Karl Friston for helpful comments on the analysis and interpretation of the results.

This work was supported by Progetti di Ricerca Grandi, Sapienza University of Rome (protocol number RG120172B8343252), through the project “Cerebro-cerebellar predictive systems for interpersonal interactions: integrating motion kinematics, autonomic monitoring, fMRI and lesion approaches in virtual reality,” and by a Human Frontier Postdoctoral Fellowship awarded to F.B. (LT0002/2024-L). Participants were compensated through an Avvio alla Ricerca grant from Sapienza University of Rome to F.B. (protocol number AR1221816BF80C62) within the project “Neural correlates of online monitoring of visuomotor actions: a virtual reality paradigm.”

## Author Contributions

M.T., F.B., and G.G. designed research; M.T., F.B., K.V., A.S.D., and R.C. performed research; M.T., F.B., and G.G. contributed to the analytic tools; M.T., F.B., and G.G. analyzed data; and M.T., F.B., and G.G. wrote the paper.

## Supporting Information Text

### Apparatus (full description)

Data were acquired using a 3T Siemens Prisma MR scanner (Siemens Medical Systems, Erlangen, Germany) at the IRCCS Santa Lucia Foundation (Rome, Italy). Real-time tracking and streaming of hand movements during fMRI acquisition were achieved with MOTUM (Motion Online Tracking Under MRI), a custom-developed system integrating three primary hardware components and dedicated software modules, as described in full by Bencivenga and Tani et al. (1). Briefly, the motion capture component consists of three electromagnetically shielded 12 MP cameras (Oqus 500 MRI, Qualisys, Göteborg, Sweden) mounted on the scanner room wall facing the bore entrance. The cameras were positioned to maximize depth of field, enabling tracking of infrared-reflective markers attached to the participant’s right arm within the scanner bore. Although the cameras could in theory track single fingers, the limited frontal field of view inside the scanner made reliable identification of finger markers challenging. Therefore, an MRI-compatible kinematic glove (5DT Data Glove Ultra, Fifth Dimension Technologies, Pretoria, South Africa) equipped with 14 sensors (two per finger, plus four inter-finger sensors) was used to measure individual finger flexion and extension. Importantly, the glove captured only finger movements and was uninformative about wrist or forearm position and orientation, which were instead obtained from the camera system. The virtual environment was presented through high-definition MR-compatible binocular goggles (VisualSystem HD, NordicNeuroLab, Bergen, Norway) featuring 1920×1080 resolution at 60 Hz with separate displays for each eye. Audio instructions were delivered through MR-compatible headphones (OptoActive II, Optoacoustics Ltd, Mazor, Israel). Key software components included Qualisys Track Manager (QTM), which captured data from the cameras, identified markers, and reconstructed 3D motion, plus Unity (Unity Technologies, San Francisco, USA), which received streamed data from QTM via TCP/IP and from the glove via serial connection to animate a humanoid avatar. Motion capture data and finger flexion measurements were integrated in real time to control the avatar within the virtual environment, presented from a first-person viewpoint through the goggles. Further technical specifications, including camera configuration, sampling rates, streaming protocols, and MRI synchronization procedures, are detailed in Bencivenga and Tani et al. (1).

### Procedure (full description)

Bencivenga and Tani et al. (1) provide a comprehensive description of the experimental procedures, and this section provides a brief overview. Each session began with system calibration to establish a room-based right anterior superior (RAS) coordinate system by recording a moving T-shaped calibration object with three markers while an L-shaped reference structure remained stationary at a predefined location.

Participants were then fitted with the kinematic glove on their right hand. Five spherical infrared-reflective markers (6.5 mm diameter) were attached to the participant’s right arm according to the QTM Animation Marker Set layout: one at the lateral epicondyle of the elbow, one on the forearm midway between the elbow and wrist, two on the wrist (medial and lateral aspects), and one on the dorsum of the hand proximal to the ring finger’s metacarpophalangeal joint.

Once positioned in the scanner bore with MR-compatible goggles mounted in the Siemens 64-channel head coil, participants performed four standardized hand gestures displayed in the goggles to calibrate the glove’s flexion sensors: (a) closed fist with the thumb bent over the index and middle fingers, (b) closed fist with the thumb folded into the palm and covered by the other fingers, (c) open hand with fingers fully extended and spread apart, and (d) flat hand with fingers extended and held together. These gestures established the maximum and minimum flexion values for each sensor, which were stored for subsequent immediate tracking of finger movements.

Automatic marker identification (AIM) was then performed with the participant positioned outside the scanner bore to ensure continuous marker visibility during reach-to-grasp movements, thereby training the machine-learning model used for trajectory tracking. After the table was moved to the magnet isocenter, a customized graphical user interface enabled adjustment of the virtual environment components—including target position, size, and camera settings—to match each participant’s range of motion and arm length.

Participants’ right hands rested on the scanner bed alongside their right hips. In the virtual scene, the right hand appeared on a table directly in front of their virtual body, maintaining an egocentric perspective. Before functional scanning, participants spent several minutes practicing movements to familiarize themselves with the virtual environment and establish a sense of embodiment and agency over the virtual avatar.

### Stimuli and task (full description)

A virtual reality environment that reproduced a room with a table was developed in Unity (v. 2019.4, Unity Technologies, San Francisco, USA). On the table stood a bottle-shaped object composed of two superimposed square cuboids of different thicknesses, a larger lower section and a smaller upper section. Each section carried a green button that might light up to cue the target of the reach-to-grasp movement. The scene was presented from the first-person viewpoint of a humanoid avatar, so that participants saw its right arm and hand, rendered in real time from the motion-tracking data transmitted by MOTUM.

The present study analyzes a subset of conditions from a wider experimental design. The full design crossed Instruction, a between-block factor with levels Move, Observe, Guided, Imitative, and Complementary, with Target (update, no-update) and grip type (precision, power) as event-related factors. In Move blocks the partner avatar remained still, and participants grasped the lit section at their own pace. The present analyses are restricted to the Move conditions, in which the participant acts alone, because these isolate the effect of target updating from the additional demands of interpersonal coordination, which in the joint-action conditions are themselves modulated by the update. The observation conditions are reported together with the joint-action conditions, since watching the partner is what those conditions have in common. Each set of experimental blocks was interleaved with a rest period of the same duration as a block. At the beginning of each block, an auditory instruction (0.6 s, female voice) cued participants with one of several commands, including “Move,” “Observe,” and “Rest.” Each block comprised three trials, whose onsets were jittered according to an exponential distribution (mean 5 s, range 3.5–8 s).

In the virtual scene, participants’ physical right hand—resting on the scanner bed alongside their right hip—was visually represented as resting on a table directly in front of their virtual body, preserving an egocentric viewpoint. Shortly after trial onset (0.35 s on average), one of the two green buttons lit up to indicate the target location—either the upper narrow section (requiring a precision grip with the thumb and index finger) or the lower wide section (requiring a power grip with whole-hand closure).

In Move blocks, participants performed reach-to-grasp movements toward the illuminated target without external constraints. In Observe blocks, participants remained stationary while observing a partner avatar perform movements and the bottle’s lighting cues. During Rest blocks, participants remained stationary with eyes open and no visual events presented.

Critically, on 33% of trials (update trials), the illuminated target switched to the other section at one of ten preset delays after the cue (258, 267, 348, 448, 452, 469, 470, 505, 519, or 521 ms, each used equally often), that is, around movement onset, requiring participants to reprogram their reach-to-grasp action toward the new target. The delays were derived from the kinematics of the partner animations used in the joint-action conditions, where they mark the moment at which a corrected movement becomes visible. Switches from the upper to the lower section and from the lower to the upper section were equally frequent (10 each per participant), and no-update trials were divided equally between the two sections (20 each). On the remaining 67% of trials (no-update trials), the initially cued target remained illuminated throughout movement execution. Because the two sections of the object differ in both position and size, an update always required a change in reach direction and grip type. Perturbation paradigms conventionally manipulate one component at a time to isolate the dorsomedial reaching and dorsolateral grasping circuits, whereas the natural updating of a reach-to-grasp action changes both at once, and the present manipulation preserves that coupling. The design therefore probes the updating of the action as a whole and, correspondingly, does not permit the reach and grasp components of the correction to be dissociated. Because the entire scene was rendered, the switch and its timing were under software control, allowing update and no-update trials to be randomly interleaved within a run and matched in every respect other than the switch itself.

Across five functional runs, the Move conditions in the present study comprised 60 trials per participant, embedded within a wider design of 100 blocks of three trials each. Of these 60 trials, 20 were update trials and 40 were no-update trials. Each run was internally counterbalanced, and each participant received a different pseudorandom block order. Each run lasted approximately 7.5 minutes.

Block and trial instructions were synthesized speech stimuli created using https://voicegenerator.io/ and edited to preset durations in the open-source software Audacity 3.4.2 (Audacity Team). Instructions were recorded in both English and Italian.

### Image acquisition (full description)

We acquired structural and functional images on a Siemens Magnetom Prisma 3T scanner with a Siemens 64-channel head coil using the following imaging methods: T1-weighted structural image: magnetization-prepared rapid gradient-echo (MPRAGE) sequence. Volumetric imaging included 176 slices, 1 mm isotropic resolution, field of view 256 × 256 mm², repetition time (TR) = 2,500 ms, echo time (TE) = 1.67 ms, inversion time = 1,080 ms, flip angle = 8°.

T2-weighted structural image: we used a 3D SPACE sequence that employs variable-flip-angle refocusing pulses with a nominal flip angle of 120°. The acquisition consisted of 1 mm isotropic-resolution volumes with 176 slices, a field of view of 256 × 240 mm², TR = 3,200 ms, and TE = 564 ms.

Functional whole-brain images (six runs, five task runs and one resting-state run): we used a T2*-weighted gradient-echo echo-planar imaging (EPI) sequence with a multiband factor of 6 and an isotropic voxel size of 2.4 mm (60 slices, field of view = 211 × 211 mm², TR = 800 ms, TE = 30 ms, flip angle = 52°, no in-plane acceleration) (2–4).

Two spin-echo EPI volumes for field mapping: we used phase encoding in opposite directions, no multiband acceleration, and the same dimensional and sampling properties as the functional runs (TE = 80 ms, TR = 7,060 ms).

Both 3D scans included prospective motion correction and selective reacquisition of motion-corrupted data, using interleaved 3D EPI navigators (5, 6).

Participants completed five task-based functional runs of variable length, depending on the individual trial list (mean 569.5 volumes per run, SD 19.5), and one resting-state run of 450 volumes. One participant did not complete the resting-state run. The resting-state run was not analyzed in the present work. The whole experimental session, including setup, structural and functional acquisitions, lasted approximately 80 minutes.

### Image preprocessing (full description)

Results included in this manuscript come from preprocessing performed using fMRIPrep 24.0.1 (RRID:SCR_016216) (7, 8), which is based on Nipype 1.8.6 (RRID:SCR_002502) (9).

### Anatomical data preprocessing

A total of 1 T1-weighted (T1w) images were found within the input BIDS dataset. The T1w image was corrected for intensity non-uniformity (INU) with N4BiasFieldCorrection (10), distributed with ANTs 2.5.1 (RRID:SCR_004757) (11), and used as T1w-reference throughout the workflow. The T1w-reference was then skull-stripped with a Nipype (9) implementation of the antsBrainExtraction.sh workflow (from ANTs), using OASIS30ANTs as target template. Brain tissue segmentation of cerebrospinal fluid (CSF), white-matter (WM) and gray-matter (GM) was performed on the brain-extracted T1w using fast (FSL, version unknown, RRID:SCR_002823) (12). A T2-weighted image was used to improve pial surface refinement. Brain surfaces were reconstructed using recon-all (FreeSurfer 7.3.2, RRID:SCR_001847) (13), and the brain mask estimated previously was refined with a custom variation of the method to reconcile ANTs-derived and FreeSurfer-derived segmentations of the cortical gray-matter of Mindboggle (RRID:SCR_002438) (14). Volume-based spatial normalization to two standard spaces (MNI152NLin2009cAsym, MNI152NLin6Asym) was performed through nonlinear registration with antsRegistration (ANTs 2.5.1), using brain-extracted versions of both T1w reference and the T1w template. The following templates were selected for spatial normalization and accessed with TemplateFlow (24.2.0) (15): ICBM 152 Nonlinear Asymmetrical template version 2009c [Fonov et al. (16), RRID:SCR_008796; TemplateFlow ID: MNI152NLin2009cAsym], FSL’s MNI ICBM 152 non-linear 6th Generation Asymmetric Average Brain Stereotaxic Registration Model [Evans et al. (17), RRID:SCR_002823; TemplateFlow ID: MNI152NLin6Asym]. Grayordinate “dscalar” files containing 91k samples were resampled onto fsLR using the Connectome Workbench (18).

### Functional data preprocessing

For each of the 6 BOLD runs found per subject (across all tasks and sessions), the following preprocessing was performed. First, a reference volume was generated, using a custom methodology of fMRIPrep, for use in head motion correction. Head-motion parameters with respect to the BOLD reference (transformation matrices, and six corresponding rotation and translation parameters) are estimated before any spatiotemporal filtering using mcflirt (FSL) (19). The estimated fieldmap was then aligned with rigid-registration to the target EPI (echo-planar imaging) reference run. The field coefficients were mapped on to the reference EPI using the transform. The BOLD reference was then co-registered to the T1w reference using bbregister (FreeSurfer) which implements boundary-based registration (20). Co-registration was configured with six degrees of freedom. The aligned T2w image was used for initial co-registration. Several confounding time-series were calculated based on the preprocessed BOLD: framewise displacement (FD), DVARS and three region-wise global signals. FD was computed using two formulations following Power (absolute sum of relative motions, Power et al. (21)) and Jenkinson (relative root mean square displacement between affines, Jenkinson et al. (19)). FD and DVARS are calculated for each functional run, both using their implementations in Nipype (following the definitions by Power et al. (21)). The three global signals are extracted within the CSF, the WM, and the whole-brain masks. Additionally, a set of physiological regressors were extracted to allow for component-based noise correction (CompCor) (22). Principal components are estimated after high-pass filtering the preprocessed BOLD time-series (using a discrete cosine filter with 128s cut-off) for the two CompCor variants: temporal (tCompCor) and anatomical (aCompCor). tCompCor components are then calculated from the top 2% variable voxels within the brain mask. For aCompCor, three probabilistic masks (CSF, WM and combined CSF+WM) are generated in anatomical space. The implementation differs from that of Behzadi et al. in that instead of eroding the masks by 2 pixels on BOLD space, a mask of pixels that likely contain a volume fraction of GM is subtracted from the aCompCor masks. This mask is obtained by dilating a GM mask extracted from the FreeSurfer’s aseg segmentation, and it ensures components are not extracted from voxels containing a minimal fraction of GM. Finally, these masks are resampled into BOLD space and binarized by thresholding at 0.99 (as in the original implementation). Components are also calculated separately within the WM and CSF masks. For each CompCor decomposition, the k components with the largest singular values are retained, such that the retained components’ time series are sufficient to explain 50 percent of variance across the nuisance mask (CSF, WM, combined, or temporal). The remaining components are dropped from consideration. The head-motion estimates calculated in the correction step were also placed within the corresponding confounds file. The confound time series derived from head motion estimates and global signals were expanded with the inclusion of temporal derivatives and quadratic terms for each (23). Frames that exceeded a threshold of 0.5 mm FD or 1.5 standardized DVARS were annotated as motion outliers. Additional nuisance timeseries are calculated by means of principal components analysis of the signal found within a thin band (crown) of voxels around the edge of the brain, as proposed by Patriat et al. (24). The BOLD time-series were resampled onto the left/right-symmetric template “fsLR” using the Connectome Workbench (18). A “goodvoxels” mask was applied during volume-to-surface sampling in fsLR space, excluding voxels whose time-series have a locally high coefficient of variation. Grayordinates files (18) containing 91k samples were also generated with surface data transformed directly to fsLR space and subcortical data transformed to 2 mm resolution MNI152NLin6Asym space. All resamplings can be performed with a single interpolation step by composing all the pertinent transformations (i.e. head-motion transform matrices, susceptibility distortion correction when available, and co-registrations to anatomical and output spaces). Gridded (volumetric) resamplings were performed using nitransforms, configured with cubic B-spline interpolation.

### Region definition and time-series extraction (additional details)

We focused on a subset of regions known to have an essential role in reaching and grasping, based on anatomical and functional evidence from human and non-human primate studies: the anterior intraparietal sulcus (aIPS), the parietal reach region (PRR), the ventral and dorsal premotor cortex (PMv, PMd), the supplementary motor area (SMA), and the primary motor cortex (M1). PRR and PMd form the dorsomedial circuit, mainly tuned to the direction of the reach, and aIPS and PMv the dorsolateral circuit, mainly involved in grip specification, while SMA and M1 are frontal motor areas shared by the two circuits. These regions correspond to those modeled in our previous dynamic causal modeling (DCM) studies of grasping and visuomotor tasks (see Model specification), so that the coupling could be compared across studies. All of them were in the left hemisphere, contralateral to the moving hand, because the model focused on how the update is computed in the circuits that control that hand. For this reason it did not include the right supramarginal gyrus, which showed the strongest effect of updating. This selection balanced theoretical completeness with computational tractability, since every added region or connection rapidly enlarges the space of possible models (25).

Regions were delineated with the watershed segmentation (26) described in the main text, using threshold-free mapping and the following anatomical landmarks. aIPS was located in the anterior portion of the intraparietal sulcus, and PRR/MIP in the medial bank of the posterior intraparietal sulcus, anterior to the parieto-occipital sulcus. PMv and PMd were located in the ventral and dorsal precentral gyri, respectively, and M1 on the hand knob of the precentral gyrus. SMA was located on the medial wall, anterior to the vertical projection of the anterior commissure. A region-of-interest (ROI) analysis confirmed that update trials elicited a stronger response than no-update trials in lM1 (t(20) = 4.61, p = 0.001, dz = 1.01), lSMA (t(20) = 3.71, p = 0.007, dz = 0.81), and lPMd (t(20) = 3.56, p = 0.008, dz = 0.78), but not in lPMv (t(20) = 2.04, p = 0.165, dz = 0.44), laIPS (t(20) = 1.44, p = 0.331, dz = 0.31), or lPRR (t(20) = 0.58, p = 0.565, dz = 0.13), with p values Holm-corrected for the six regions.

The duration modulator was left out of the general linear model (GLM) used for time-series extraction, because it was not an input of the DCM and would otherwise have been removed with the effects of no interest.

### Model specification (full description)

DCM combines a bilinear model of neural dynamics with an extended balloon model of the hemodynamic response (27–29). The derivative of the hidden neural states is expressed as a function of intrinsic coupling (A matrix), modulatory effects of experimental inputs on connectivity (B matrix), and direct effects of driving inputs on neural states (C matrix).

The A matrix included the connections listed in the main text and a self-connection for each region. The connections followed the organization of the macaque parieto-frontal network into a dorsomedial and a dorsolateral circuit, each reciprocally connected with the frontal motor areas, as described by tract-tracing studies (30–32). Bayesian model reduction at the group level then removed those not supported by the data. Since we did not center the input, the A matrix represents connectivity when neither modeled input is present, that is, outside the modeled reach-to-grasp trials (33).

The B matrix captured the modulatory effects of each input on a set of endogenous connections modeled in the A matrix. We adopted a data-informed approach based on the DCM results from our previous studies on grasping (34, 35) and on visuomotor tasks across effectors (36). Both inputs could modulate the same connections: reciprocal connections between each parietal node and its premotor target, between the two parietal nodes, between the two lateral premotor nodes, and between each lateral premotor node and the supplementary motor area. They could also modulate the projections from both lateral premotor nodes and from the supplementary motor area onto the primary motor cortex, and the self-connections of all six regions.

The C matrix let both inputs drive the network through aIPS and PRR.

### Estimation and group-level analysis (additional details)

Model inversion used the Variational Laplace estimation scheme (37), which finds the predicted time series that best fits the observed time series while penalizing deviations of the parameters from their prior values, thereby maximizing the negative variational free energy as a score of model quality. Models explained 10.0% to 35.5% of the BOLD variance (median 24.4%), computed with spm_dcm_fmri_check (33). At the group level, the parametric empirical Bayes (PEB) scheme carries the full posterior density of each model and weights its contribution by its certainty, so that poorly identified models influence the group estimate little (38–40).

Bayesian model reduction used a greedy search over reduced models, pruning the parameters with the least evidence (40, 41), and Bayesian model averaging weighted the parameters of the reduced models by their evidence (42). The posterior probability compared with the 0.95 threshold is the probability that a parameter is present rather than absent. Bayesian contrasts (43) were computed on the PEB posterior before model reduction, because a pruned parameter has a mean and a variance fixed near zero, and any difference involving it would appear certain.

### Tables S1 and S2

Table S1 lists the clusters of the effect of movement and of the update > no-update contrast. Cortical peaks are labeled with the HCP-MMP1 parcellation (44) and cerebellar peaks with the AAL3 atlas (45), whose template differs slightly from the MNI152NLin6Asym space of the data, so labels near lobule borders are approximate. Table S2 lists the Bayesian contrasts between update and no-update trials in the DCM.

**Table S1.**
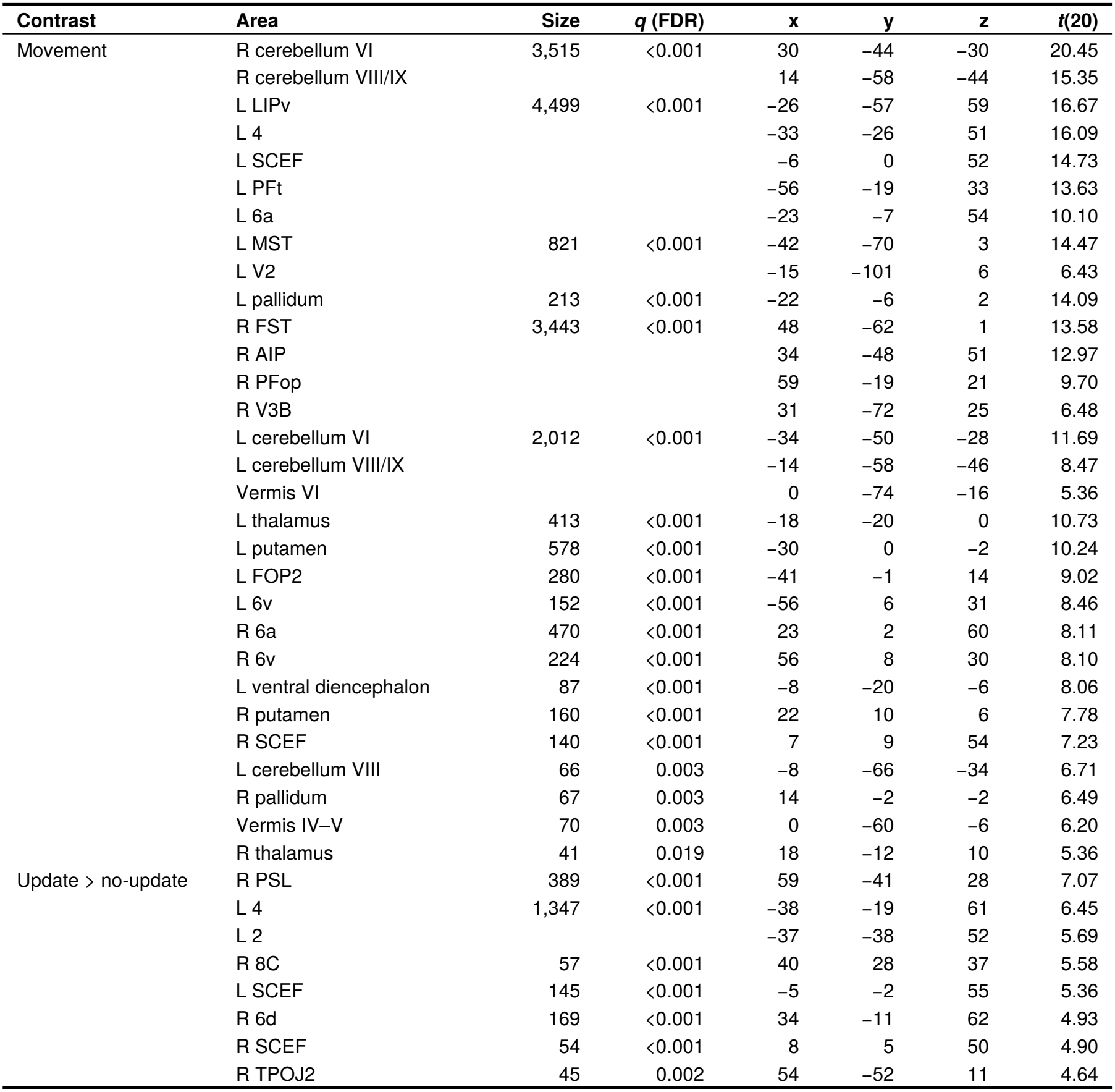
Clusters of significant activation for movement versus the implicit baseline (update and no-update trials pooled) and for the update > no-update contrast. Clusters are significant at *q* < 0.05 (topological false discovery rate [FDR], cluster-forming threshold *p* < 0.001 uncorrected). Secondary peaks within a cluster are listed without cluster statistics. Area: HCP-MMP1 area at the peak vertex for cortical peaks (L and R, left and right hemisphere), AAL3 lobule for cerebellar peaks, structure for other subcortical peaks. Size in grayordinates. x, y, z: MNI coordinates (mm).

**Table S2.**
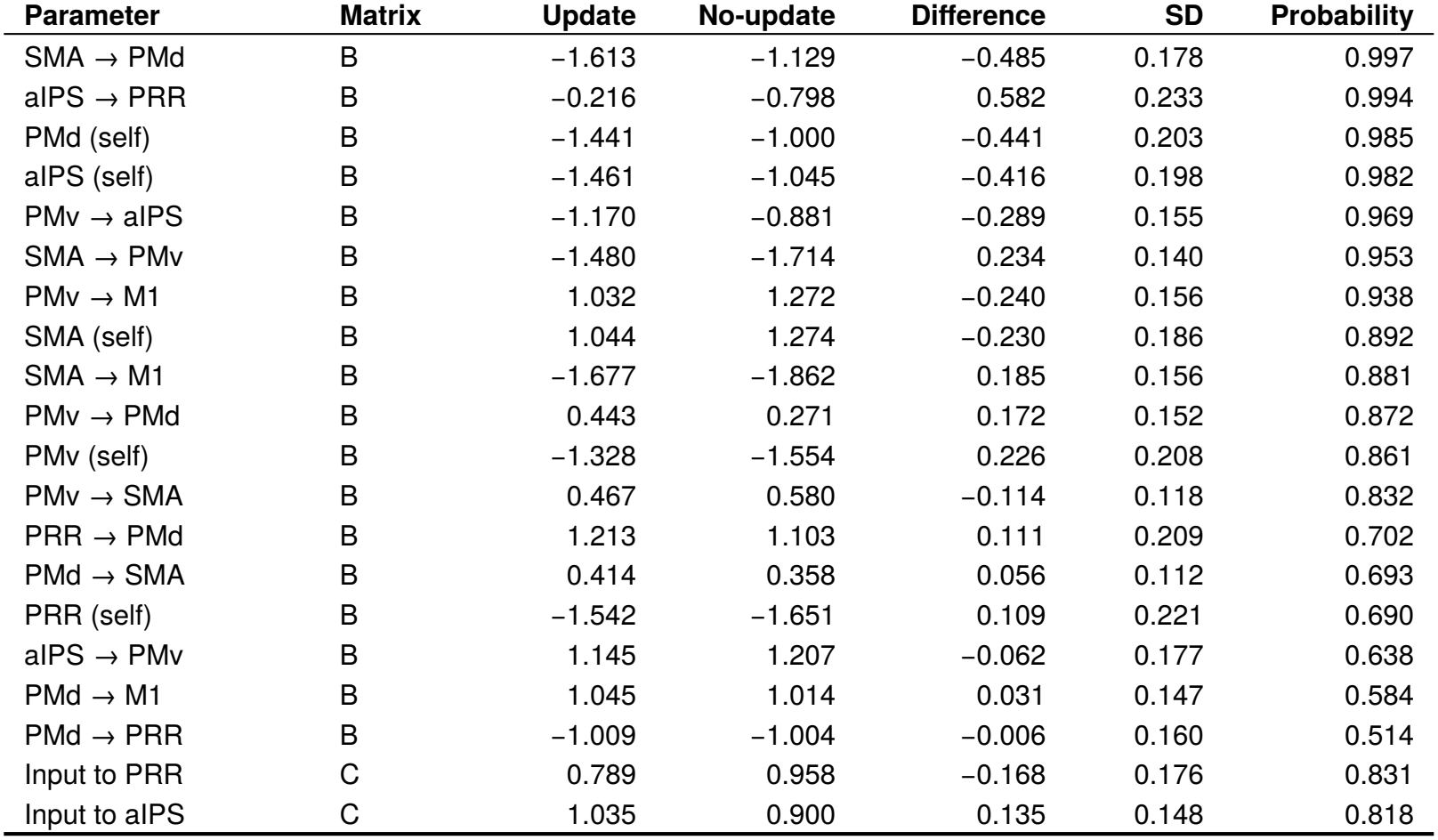
Bayesian contrasts between update and no-update trials in the DCM. Posterior means of the modulatory parameters (B) and of the driving inputs (C) for update and no-update trials, taken from the PEB posterior before Bayesian model reduction, their difference (update minus no-update) with its posterior SD, and the posterior probability that the difference has the sign shown. Contrasts were computed for the two driving inputs and for the connections whose modulation had a posterior probability above 0.95 in at least one condition. Differences with a posterior probability above 0.95 were considered reliable. Between-region parameters and inputs are in hertz. Self-connections are log-scaled: positive values denote greater self-inhibition and negative values disinhibition. *N* = 21.

| **Parameter** | **Matrix** | **Update** | **No-update** | **Difference** | **SD** | **Probability** |
|---|---|---|---|---|---|---|
| SMA → PMd | B | −1.613 | −1.129 | −0.485 | 0.178 | 0.997 |
| aIPS → PRR | B | −0.216 | −0.798 | 0.582 | 0.233 | 0.994 |
| PMd (self) | B | −1.441 | −1.000 | −0.441 | 0.203 | 0.985 |
| aIPS (self) | B | −1.461 | −1.045 | −0.416 | 0.198 | 0.982 |
| PMv → aIPS | B | −1.170 | −0.881 | −0.289 | 0.155 | 0.969 |
| SMA → PMv | B | −1.480 | −1.714 | 0.234 | 0.140 | 0.953 |
| PMv → M1 | B | 1.032 | 1.272 | −0.240 | 0.156 | 0.938 |
| SMA (self) | B | 1.044 | 1.274 | −0.230 | 0.186 | 0.892 |
| SMA → M1 | B | −1.677 | −1.862 | 0.185 | 0.156 | 0.881 |
| PMv → PMd | B | 0.443 | 0.271 | 0.172 | 0.152 | 0.872 |
| PMv (self) | B | −1.328 | −1.554 | 0.226 | 0.208 | 0.861 |
| PMv → SMA | B | 0.467 | 0.580 | −0.114 | 0.118 | 0.832 |
| PRR → PMd | B | 1.213 | 1.103 | 0.111 | 0.209 | 0.702 |
| PMd → SMA | B | 0.414 | 0.358 | 0.056 | 0.112 | 0.693 |
| PRR (self) | B | −1.542 | −1.651 | 0.109 | 0.221 | 0.690 |
| aIPS → PMv | B | 1.145 | 1.207 | −0.062 | 0.177 | 0.638 |
| PMd → M1 | B | 1.045 | 1.014 | 0.031 | 0.147 | 0.584 |
| PMd → PRR | B | −1.009 | −1.004 | −0.006 | 0.160 | 0.514 |
| Input to PRR | C | 0.789 | 0.958 | −0.168 | 0.176 | 0.831 |
| Input to aIPS | C | 1.035 | 0.900 | 0.135 | 0.148 | 0.818 |

